# AlphaGenome 2 predicts the direction, but rarely the presence, of allelic regulatory effects at neurodegenerative risk loci: a pre-specified evaluation

**DOI:** 10.64898/2026.12.03.771044

**Authors:** Francesc X. Guix

**Author notes:** **Corresponding author:** Francesc X. Guix,.

## Abstract

Sequence-to-function models are used to nominate causal variants at genome-wide association study (GWAS) loci, but their performance at neurodegenerative risk loci has not been tested against pre-specified criteria. From fine-mapped credible sets for Parkinson’s disease, Alzheimer’s disease and related dementias, and dementia with Lewy bodies, we evaluated AlphaGenome 2 in five stages, each with a plan frozen before querying the model. Credible-set variants were not predicted to be more disruptive than genome-wide matched null variants in cortical cell types (minimum *q* = 0.38), although the positive control, *BIN1* rs6733839, was recovered in microglia. Conditioning the model on substantia nigra single-nucleus profiles nominated a dementia with Lewy bodies *SNCA* 5′ signal in dopaminergic neurons (*z* = 5.39), but it did not survive a linkage-disequilibrium block null, read-depth matching or published allelic data. Against massively parallel reporter assays (MPRA) of Alzheimer’s disease and progressive supranuclear palsy loci, predicted accessibility effects separated allele-skewed from null variants within loci (AUROC 0.59), but 95% of comparisons came from the *MAPT* locus; excluding that locus and the MHC, it was 0.54 (*P* = 0.13). The direction of strong predictions was more reliable. Top-quartile predictions matched the measured direction for 76% of skewed variants in HEK293T cells, and for 68% in a pre-specified replication in an independent *MAPT* MPRA in iPSC-derived neurons (*P* = 0.006). Two further HEK293 assays showed no signal. AlphaGenome 2 is more useful for predicting which allele raises regulatory activity at high-scoring variants than for ranking all variants in a risk locus.

## Introduction

Most risk loci for Parkinson’s disease (PD), Alzheimer’s disease and related dementias (ADRD) and dementia with Lewy bodies (DLB) are non-coding, and linkage disequilibrium (LD) often leaves dozens of credible variants per signal (Nalls et al. 2019; Chia et al. 2021; Bellenguez et al. 2022). Statistical fine-mapping narrows these sets but cannot separate variants in strong LD (Wang et al. 2020). Massively parallel reporter assays (MPRA) measure allelic regulatory activity directly, but they are run in few cell types and agree only partly with each other (Cooper et al. 2022; Farrow et al. 2024).

Sequence-to-function models offer a third route: predicting the regulatory consequence of each allele from DNA sequence. AlphaGenome predicts chromatin accessibility, transcription and other regulatory readouts from 1 Mb of sequence (Avsec et al. 2026). AlphaGenome 2 adds conditioning on a target cell type or state, which can be inferred from user-supplied single-cell expression profiles; in principle this lets it score variants in disease-relevant cells, such as nigral dopaminergic neurons, that it was not trained on (Gayoso et al. 2026). Earlier sequence-to-expression models often predicted the wrong direction for expression differences between individuals (Huang et al. 2023; Sasse et al. 2023), and most published evaluations pool many traits and do not fix the test before seeing the results. How well the newer models identify functional variants at neurodegenerative risk loci is not known.

We ran a staged, pre-specified evaluation (Fig. 1). Each stage had a written plan, checksummed before any model query, and the decision to run the next stage was taken after seeing the previous one. We asked two questions. First, are credible-set variants at these loci predicted to be more disruptive than matched null variants, overall or in specific cell types? Second, among variants assayed by MPRA, does the model identify those with allelic activity, and does it predict the direction of their effect?

**Fig. 1.**
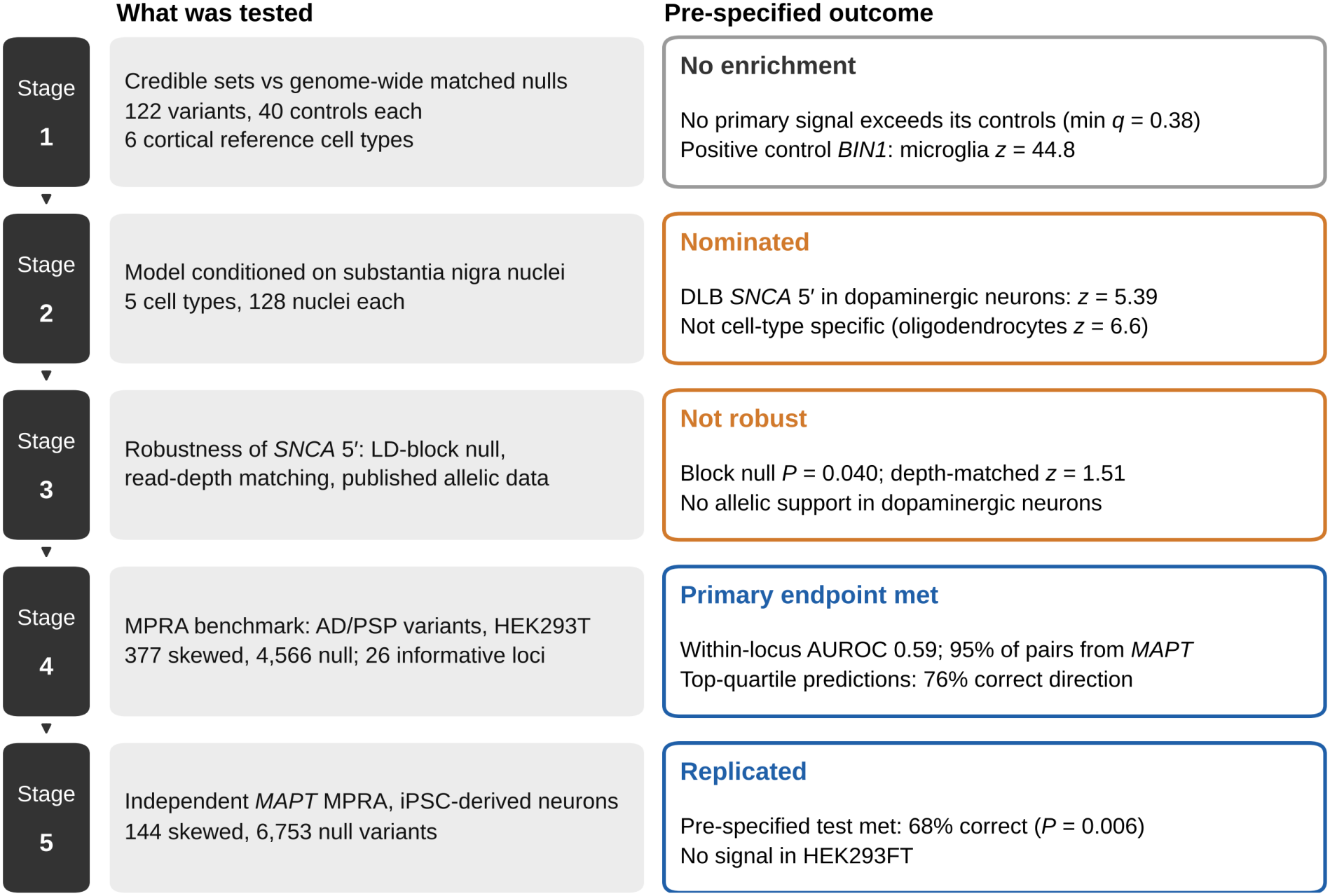
Study design and pre-specified outcomes. Stages are numbered in the order they were run; each had a frozen analysis plan before any model query. Rows give what was tested and the pre-specified outcome. Grey, no enrichment; orange, a signal nominated but not robust; blue, primary endpoint met or replicated. *z*, standardised effect against matched controls; *q*, false discovery rate-adjusted *P*; *P*, empirical or binomial *P*. AUROC, area under the receiver operating characteristic curve; DLB, dementia with Lewy bodies; MPRA, massively parallel reporter assay; AD, Alzheimer’s disease; PSP, progressive supranuclear palsy; iPSC, induced pluripotent stem cell

## Materials and methods

### Study design and pre-specification

The evaluation had five stages, numbered 1–5 in the order they were run (Fig. 1). Each stage had a written analysis plan (JSON) whose SHA-256 checksum was recorded before the first model query of that stage. The plan fixed inputs, scores, endpoints, tests, thresholds and random seeds. Deviations were recorded as amendments with their own checksums. Before stage 4, only a three-variant timing test was run before the plan was frozen.

### GWAS, signals and credible sets

We used harmonised GWAS Catalog summary statistics, checked against the provider’s MD5 sums, for PD (GCST009325; Nalls et al. 2019), ADRD (GCST90027158; Bellenguez et al. 2022), DLB (GCST90001390; Chia et al. 2021) and amyotrophic lateral sclerosis (ALS; GCST90027164; van Rheenen et al. 2021). The ALS GWAS was used only to exclude its associated regions from the null pool; no ALS signal was tested. The signals and their 95% credible sets came from an earlier, unpublished analysis of the same data by the author, which fine-mapped each locus with SuSiE (Wang et al. 2020) and tested colocalisation between traits (Giambartolomei et al. 2014). The resulting credible sets, with the PIP of each variant, are included in the Zenodo deposit. Reference alleles were verified against GRCh38 with the Ensembl REST API.

Ten signals entered stage 1, with 122 credible-set variants in total (Table S1). Five were primary: *TMEM175* (ADRD), *SETD1A/KAT8* (ADRD and PD), *SNCA* 5′ (DLB) and *SNCA* 3′ (PD), with 93 variants. *BIN1* rs6733839 (ADRD) was the positive control. The other four (*BIN1* in DLB, *SNCA* 5′ in PD, a distal *SNCA* signal in PD and a coding *TMEM175* signal in PD) were comparators or secondary signals and were not part of the primary family. One amendment, made before the final stage-1 analysis, corrected an allele-ordering error in variant keys that had excluded 44 candidates. Forty-two were recovered; two in the PD *SETD1A/KAT8* set (16_30918123_C_G and 16_30960489_A_C) could not be reassigned and were excluded, leaving that set with 31 variants.

### Matched null variants (stage 1)

Null pool variants had *P* ≥ 0.05 in the PD, ADRD and DLB GWAS and minor allele frequency (MAF) ≥ 0.01. They lay more than 1 Mb from any genome-wide significant variant in any of the four GWAS, and outside chr6:25–34 Mb (MHC) and chr17:44–47.3 Mb (*MAPT*). A deterministic hash sample of about 1 in 25 eligible variants gave 207,282 single-nucleotide variants. Each candidate was matched to 40 controls on genomic class, MAF (± 0.02), distance to the nearest protein-coding transcription start site (TSS; ratio ≤ 1.5, with a 500 bp offset) and protein-coding gene density within ± 500 kb (ratio ≤ 1.5), using Ensembl release 116. Controls could be shared between candidates: the 4,880 matched slots were filled by 1,279 unique variants. Sharing reduces the number of independent controls and can narrow the null slightly, which would favour finding enrichment; it therefore cannot explain the negative stage-1 result.

### AlphaGenome 2 queries

We used the AlphaGenome Python client 2.0.0 (model v2) with 1 Mb input windows and the recommended scorers. Stages 1–3 used single-cell accessibility (SC_ATAC) and expression (SC_GENE_EXPRESSION) scorers; stages 4–5 used DNase and ATAC scorers (centre-masked, 501 bp, difference of log2 sums). Only observed, not imputed, tracks entered primary analyses. Each context used had an observed track for its primary assay: one ENCODE DNase-seq track for glutamatergic neurons (CL:0000679) and one DNase-seq and one ATAC-seq track for HEK293T; imputed tracks returned for the same contexts were discarded. Stage 1 used six dorsolateral prefrontal cortex reference contexts: glutamatergic neurons, MGE-derived interneurons, astrocytes, oligodendrocytes, oligodendrocyte precursor cells and microglia. Stages 2–3 conditioned the model on 128 cells per cell type from CZ CELLxGENE Census (release 2025-11-08; CZI Cell Science Program et al. 2025), with raw UMI counts and Ensembl gene identifiers. Dopaminergic and other neurons came from Kamath et al. (2022), and oligodendrocytes, astrocytes and microglia from the substantia nigra dissection of Siletti et al. (2023). Stages 4–5 used biosample contexts: HEK293T (EFO:0001184), glutamatergic neuron (CL:0000679), brain astrocyte (UBERON:0000955_CL:0000127) and neural progenitor (CL:0011020).

### Signal statistic (stages 1–3)

For each signal and endpoint, the statistic *T* was the PIP-weighted mean absolute predicted effect over the credible set. For expression, the per-variant effect was the maximum absolute effect across genes in the window; the primary endpoints (ATAC_MAX, GEX_MAX) took the maximum across cell types, and per-cell-type endpoints were exploratory. The null distribution of *T* came from replacing each candidate with a randomly chosen matched control (20,000 resamples). We report *z* = (*T* − null mean)/null SD and a one-sided empirical *P*, with Benjamini–Hochberg correction within the primary family of ten tests (five signals × two endpoints).

Stage 2 pre-specified three contrasts (Table 1). Stage 3 added three robustness tests for the DLB *SNCA* 5′ signal, each judged against a pre-specified threshold of *z* ≥ 3. First, an LD-block null replaced the whole credible set with 100 blocks of null variants matched in size and PIP distribution; *P* = (*k* + 1)/(*n* + 1), where *k* is the number of the *n* = 100 null blocks reaching the observed *T*. The number of blocks was fixed in the plan to bound the number of model queries, so the smallest attainable *P* was 0.0099. Second, binomial thinning reduced the dopaminergic-neuron UMI counts to the glial median (4,876 UMIs per cell). Third, an independent resample drew another 128 dopaminergic neurons at full depth.

**Table 1.**
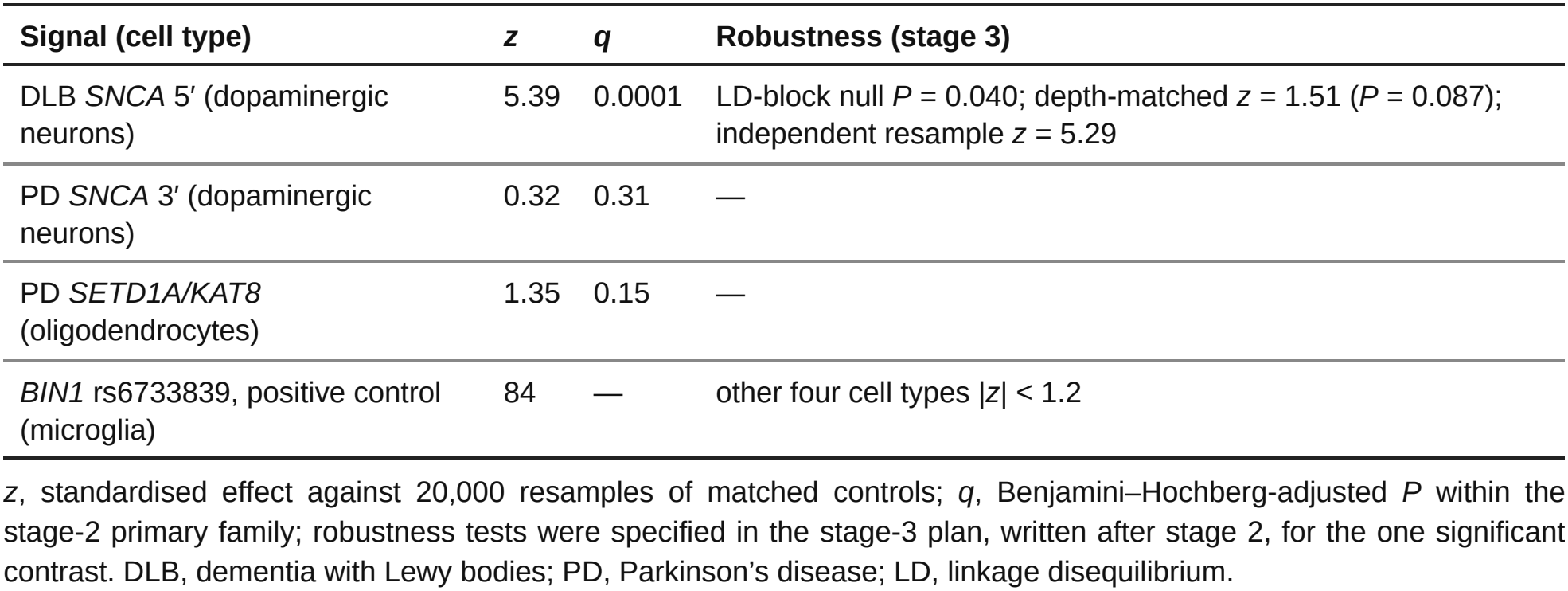
Pre-specified substantia nigra contrasts (stages 2–3)

A follow-up stage with its own frozen plan (stage 3b) added two analyses. First, to separate the study of origin from the cell type, we drew 128 healthy oligodendrocytes, astrocytes and microglia each from Kamath et al. (2022), the source of both neuronal conditions, and rescored the stage-2 signals against the same controls. Kamath control glia are stored in CELLxGENE Census as non-primary copies, so they were selected without the primary-data filter. Their median depths were 6,557, 8,726 and 4,749 UMIs per cell, against 27,592 in the dopaminergic neurons. The pre-specified criterion for dopaminergic specificity of the DLB *SNCA* 5′ signal was *z* ≥ 3 in dopaminergic neurons and a higher *z* than in each Kamath glial type. Second, to check that binomial thinning does not erase a true signal, we thinned the stage-2 microglia by the same fraction as the dopaminergic neurons in stage 3 (0.177; median 2,643 to 460 UMIs per cell) and rescored the *BIN1* control, with a criterion of *z* ≥ 3.

### MPRA labels

*Cooper et al. (2022)*. We used barcode counts from GEO GSE163855 and the authors’ repository. Barcodes with mean plasmid count ≥ 10 were kept. Per-barcode activity was log2 of mean RNA counts per million (CPM) over mean plasmid CPM, each plus 0.5. Reference and alternative alleles were compared with a two-sided Mann–Whitney test, requiring at least five barcodes per allele, with Benjamini–Hochberg correction run separately for the stage-1 library and for variants new in the stage-2 library. Of 5,279 measurable variants (4,818 in the first library and 461 new in the second), 5,269 mapped uniquely from hg19 to GRCh38 (UCSC chain, + strand). Skewed variants had *q* < 0.01 (377), null variants *q* > 0.10 (4,566), and the remaining 326 were excluded.

*Farrow et al. (2024)*. Skewed variants had adjusted *P* < 0.05 in their supplementary table 7. Null variants were tested variants not excluded for low barcode counts (supplementary table 8) and absent from table 7.

*Hauser et al. (2026)*. We used published statistics (supplementary tables 12–13). Skewed variants had adjusted *P* < 0.05 and null variants adjusted *P* > 0.5.

### MPRA analyses

Loci were variants of one study on one chromosome separated by less than 1 Mb. In the Hauser data, which cover one locus, blocks of variants separated by less than 1 kb (regulatory elements) took the place of loci. The stratified AUROC summed Mann–Whitney *U* over loci and divided by the summed number of skewed–null pairs; *P* values came from permuting labels within loci (10,000 permutations). The PIP comparator was the Wakefield approximate Bayes factor (prior variance *W* = 0.04; Wakefield 2009), normalised within each locus over variants present in the GWAS. It was computed for Cooper loci with a genome-wide significant ADRD variant and for Farrow loci with a genome-wide significant PD variant. A logistic model with locus fixed effects tested whether AlphaGenome 2 added to the PIP.

Sign agreement compared the sign of the mean predicted DNase effect (alternative minus reference) with the sign of the MPRA effect, with a binomial test against 0.5. Quartiles of absolute predicted effect were defined over all scored variants of each dataset (skewed, null and intermediate; 1,317– 1,318 per quartile for Cooper); agreement was then computed among the skewed variants in each quartile. In stage 5 the one-sided test in the top quartile, in neurons, was pre-specified as primary. Two further analyses were added after the planned stages and are labelled as post hoc: a block-level sign test that kept one variant per block (the one with the largest predicted effect; 1-kb blocks for Cooper), and the concordance between the two MPRA studies at shared variants.

### Software and use of AI tools

Analyses ran in Google Colab (Python 3.13, pandas, SciPy, statsmodels); CELLxGENE Census 1.18 ran in an isolated environment. An AI assistant (Claude, Anthropic) was used to write and run analysis code under the author’s direction, to prepare figures and to draft and edit the text. The author designed the study, approved each analysis plan, checked the results and takes full responsibility for the content.

## Results

### Credible-set variants are not globally enriched for predicted effects (stage 1)

No primary signal was predicted to be more disruptive than its matched controls in six cortical cell types (Table S1). The largest primary *z* was 1.98 (PD *SETD1A/KAT8*, expression), and the minimum *q* across the ten primary tests was 0.38. The positive control behaved as expected for expression: *BIN1* rs6733839, a known microglial regulatory variant, had a predicted expression effect specific to microglia (*z* = 44.8; other cell types *z* ≤ 2.9). One pre-specified check failed, however: predicted accessibility at *BIN1* was larger in MGE-derived interneurons (*z* = 8.7) than in microglia (*z* = 4.6).

### Conditioning on substantia nigra cells nominates *SNCA* 5′, but the signal is not robust (stages 2–3)

We then conditioned the model on 128 single-nucleus profiles per cell type from healthy substantia nigra. Of the three pre-specified contrasts, only the DLB *SNCA* 5′ signal in dopaminergic neurons was significant (*z* = 5.39; Table 1, Fig. 2a). The *BIN1* control was again specific to microglia (*z* = 84).

**Fig. 2.**
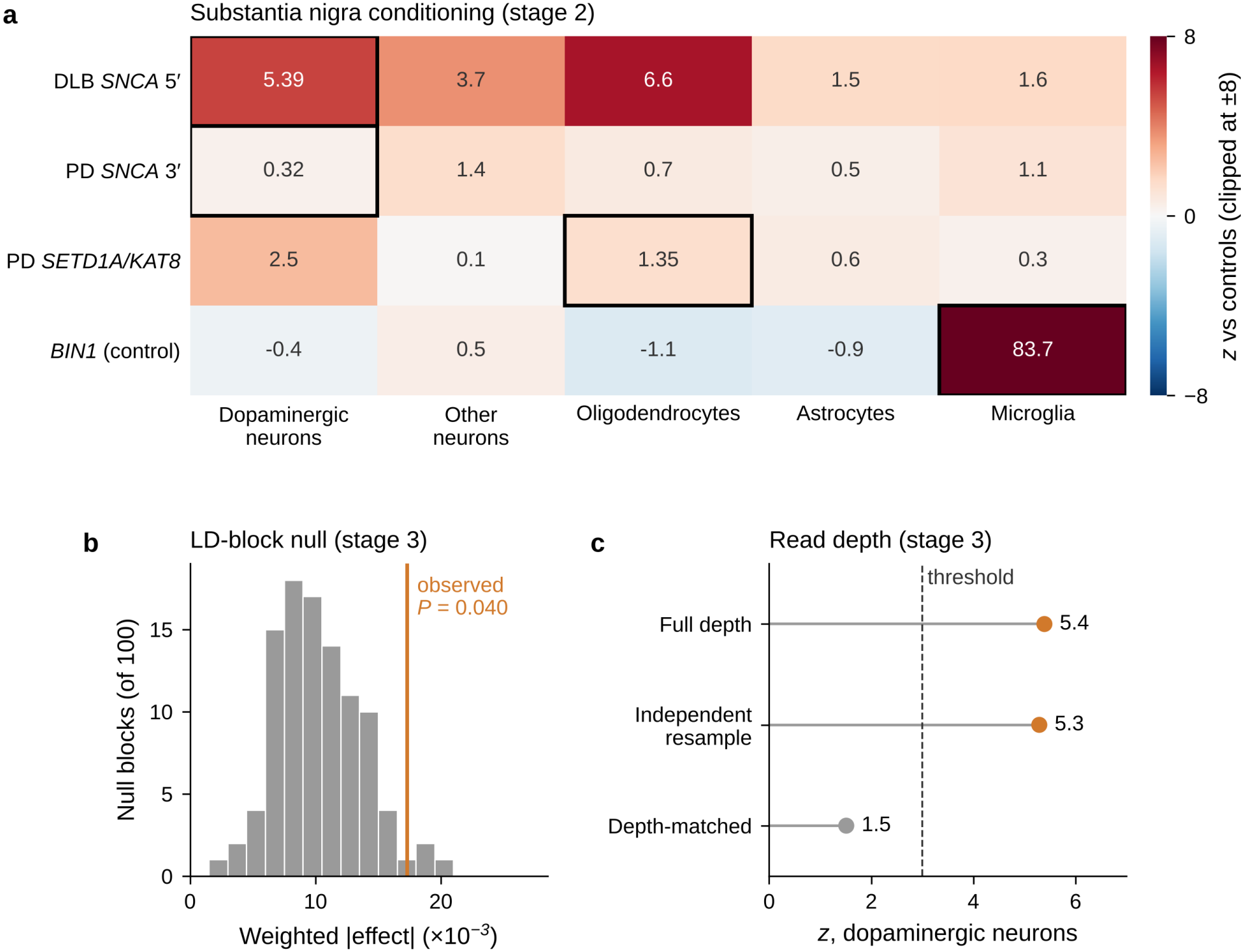
A predicted *SNCA* 5′ effect in substantia nigra dopaminergic neurons does not survive robustness tests. **a** *z*-scores of the PIP-weighted predicted expression effect of each pre-specified signal against its matched controls (20,000 substitution resamples), with AlphaGenome 2 conditioned on 128 substantia nigra nuclei per cell type (stage 2). Black frames mark the four pre-specified contrasts. Colour is clipped at |*z*| = 8 so that the *BIN1* microglia value (*z* = 84) does not flatten the scale; each cell prints its value. **b** The same statistic for the DLB *SNCA* 5′ credible set (orange line) against 100 null blocks matched in size and PIP distribution (stage 3); 3 of 100 blocks reach the observed value, *P* = (3 + 1)/(100 + 1). **c** *z* in dopaminergic neurons at full read depth, in an independent resample of 128 neurons and after binomial thinning of UMI counts to the glial median. Orange, above and grey, below the pre-specified robustness threshold (*z* = 3, dashed line). DLB, dementia with Lewy bodies; PD, Parkinson’s disease; PIP, posterior inclusion probability; LD, linkage disequilibrium; UMI, unique molecular identifier

The DLB *SNCA* 5′ signal showed several warning signs. It was not specific to dopaminergic neurons: it was larger in oligodendrocytes (*z* = 6.6) and also present in other neurons (*z* = 3.7; Fig. 2a). The credible set is large and flat, with 49 variants and a maximum PIP of 0.064 (Table S2), yet the result depended on one variant, rs3806789 (PIP 0.054; leave-one-out *P* = 0.038). Most of the predicted expression effect fell on *SNCA-AS1*, an antisense transcript that overlaps the 5′ end of *SNCA*, rather than on *SNCA* itself. An effect on *SNCA-AS1* does not exclude a downstream effect on *SNCA*, but the model does not predict one directly.

The three pre-specified robustness tests weakened the signal further (Fig. 2b, c). First, the LD-block null left it marginal: 3 of 100 null blocks reached the observed value (*P* = 0.040). Second, the dopaminergic neurons had 4–10 times more UMIs per cell than the glia. Thinning their counts to the glial depth lowered *z* from 5.39 to 1.51, below the threshold of 3, while an independent resample at full depth kept it (*z* = 5.29). Thinning changed the observed statistic only slightly (17.3 to 14.9 × 10^−3^) but raised the null mean (10.1 to 11.7 × 10^−3^) and widened the null SD from 1.3 to 2.1 × 10^−3^ (Table S3). Read depth thus changed how strongly the model separated these variants from their controls, not only the size of their predicted effect. Third, published allelic data did not support the signal in dopaminergic neurons. Eight 5′ variants were inactive in a PD MPRA (Farrow et al. 2024), and rs3806789 was not tested there. Associations with *SNCA* in single-nucleus eQTL data were nominal and confined to oligodendrocytes (Bryois et al. 2022). In allele-specific chromatin accessibility data from PD and control brains (Sigalova et al. 2026), rs3756059 (PIP 0.017 in this set; 0.118 in the PD 5′ set) showed a strong effect in astrocytes but none in dopaminergic neurons (*P* = 0.18). AlphaGenome 2 predicted only a small astrocytic effect for rs3756059 (67th percentile of variants scored), so the model did not anticipate the glial signal in the experimental data.

Two further analyses, pre-specified in a follow-up stage (stage 3b), clarify these results (Table S4). When all five cell types came from one study (Kamath et al. 2022), the DLB *SNCA* 5′ signal was again strongest in dopaminergic neurons (*z* = 5.35) and met the pre-specified criterion, but it remained present in oligodendrocytes (*z* = 4.1) and other neurons (*z* = 3.7) and was absent in astrocytes and microglia. The oligodendrocyte signal is therefore not an artefact of mixing studies, while the top ranking of dopaminergic neurons still coincides with the highest read depth in the set. The *BIN1* control was recovered in Kamath microglia (*z* = 81) and survived thinning of microglia to 18% of their reads (*z* = 68, against 83 at full depth in the same run), so binomial thinning does not by itself remove a strong true signal. An unplanned observation in the same analysis was a PD *SNCA* 3′ signal in Kamath oligodendrocytes (*z* = 5.3, three variants) that was absent in the stage-2 oligodendrocytes from Siletti et al. (2023) (*z* = 0.7); as it did not replicate across studies, we do not interpret it.

### MPRA benchmark: discrimination is driven by one locus (stage 4)

We next asked whether predicted effects identify variants with allelic activity in MPRA. The primary set was Cooper et al. (2022), who assayed AD and progressive supranuclear palsy (PSP) GWAS variants in HEK293T cells. We recomputed allelic skew from the published barcode counts with the authors’ method. This reproduced their first-library results closely: 4,818 measurable variants (published 4,732), 324 at *q* < 0.01 (published 267) and a correlation of 0.96 between library effects (published 0.94). The labelled set had 377 skewed and 4,566 null variants in 33 loci; 26 loci contained both classes, with 376 skewed and 4,537 null variants. The primary score was the absolute predicted DNase effect in HEK293T, the cell line of the assay, and the primary metric a locus-stratified AUROC: the fraction of skewed–null pairs within the same locus that were ranked correctly.

The pre-specified primary test was positive (AUROC 0.588, permutation *P* < 10^−4^; Table 2). However, the 17q21.31 (*MAPT*) locus held 226 skewed and 2,792 null variants and contributed 95% of all within-locus pairs (Fig. 3b). In the pre-specified sensitivity analysis without *MAPT* and the MHC (24 loci), the AUROC fell to 0.540 (*P* = 0.13). Locus by locus, 14 of 26 loci were above 0.5 and 10 below (unweighted mean 0.56). Because one locus dominates, bootstrap confidence intervals over loci were degenerate, and we do not report them.

**Table 2.**
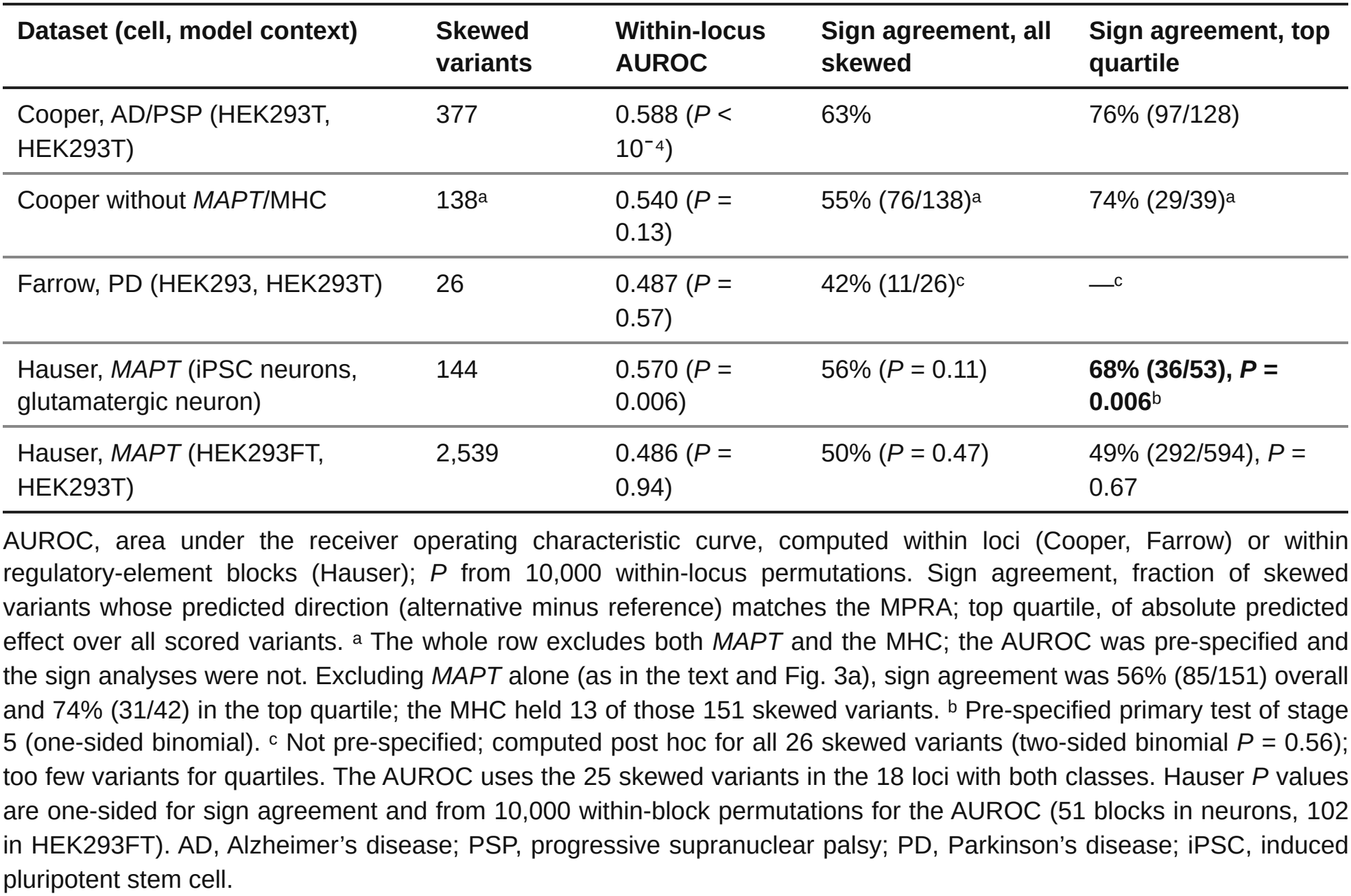
MPRA benchmarks (stages 4–5)

| **Dataset (cell, model context)** | **Skewed variants** | **Within-locus AUROC** | **Sign agreement, all skewed** | **Sign agreement, top quartile** |
|---|---|---|---|---|
| Cooper, AD/PSP (HEK293T, HEK293T) | 377 | 0.588 (*P* < 10<sup>-4</sup>) | 63% | 76% (97/128) |
| Cooper without *MAPT*/MHC | 138<sup>a</sup> | 0.540 (*P* = 0.13) | 55% (76/138)<sup>a</sup> | 74% (29/39)<sup>a</sup> |
| Farrow, PD (HEK293, HEK293T) | 26 | 0.487 (*P* = 0.57) | 42% (11/26)<sup>c</sup> | —<sup>c</sup> |
| Hauser, *MAPT* (iPSC neurons, glutamatergic neuron) | 144 | 0.570 (*P* = 0.006) | 56% (*P* = 0.11) | **68% (36/53), *P* = 0.006**<sup>b</sup> |
| Hauser, *MAPT* (HEK293FT, HEK293T) | 2,539 | 0.486 (*P* = 0.94) | 50% (*P* = 0.47) | 49% (292/594), *P* = 0.67 |

AUROC, area under the receiver operating characteristic curve, computed within loci (Cooper, Farrow) or within regulatory-element blocks (Hauser); *P* from 10,000 within-locus permutations. Sign agreement, fraction of skewed variants whose predicted direction (alternative minus reference) matches the MPRA; top quartile, of absolute predicted effect over all scored variants. <sup>a</sup> The whole row excludes both *MAPT* and the MHC; the AUROC was pre-specified and the sign analyses were not. Excluding *MAPT* alone (as in the text and Fig. 3a), sign agreement was 56% (85/151) overall and 74% (31/42) in the top quartile; the MHC held 13 of those 151 skewed variants. <sup>b</sup> Pre-specified primary test of stage 5 (one-sided binomial). <sup>c</sup> Not pre-specified; computed post hoc for all 26 skewed variants (two-sided binomial *P* = 0.56); too few variants for quartiles. The AUROC uses the 25 skewed variants in the 18 loci with both classes. Hauser *P* values are one-sided for sign agreement and from 10,000 within-block permutations for the AUROC (51 blocks in neurons, 102 in HEK293FT). AD, Alzheimer’s disease; PSP, progressive supranuclear palsy; PD, Parkinson’s disease; iPSC, induced pluripotent stem cell.

**Fig. 3.**
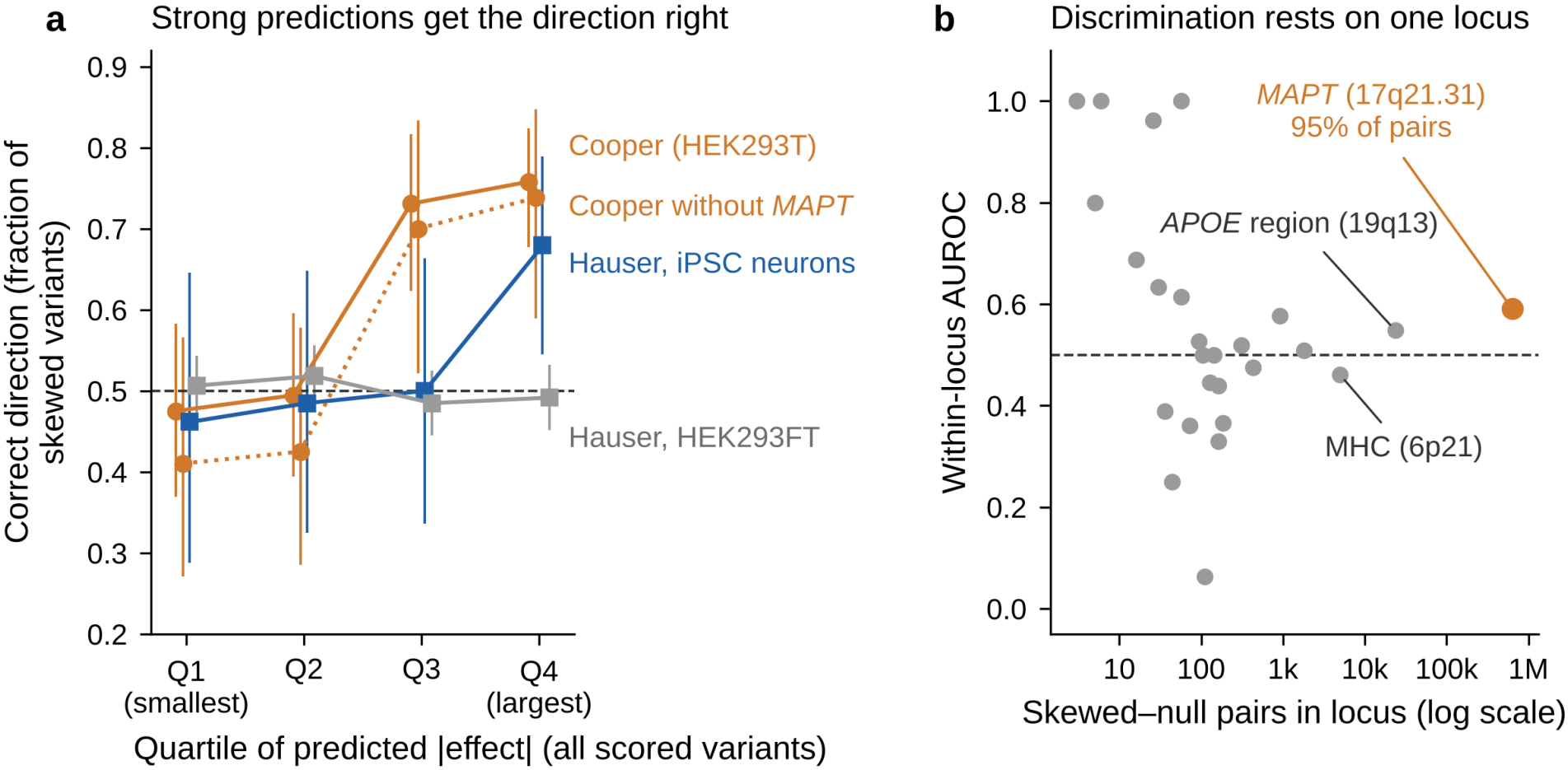
AlphaGenome 2 predicts the direction of strong allelic effects but discriminates functional variants mainly at one locus. **a** Quartiles of absolute predicted DNase effect were defined over all scored variants of each dataset (skewed, null and intermediate). For the skewed variants in each quartile, the fraction whose predicted direction (alternative minus reference) matches the MPRA is shown; bars are Wilson 95% intervals and the dashed line marks chance. Cooper et al. (2022) variants were scored in HEK293T (377 skewed variants). Hauser et al. (2026) variants were scored in the glutamatergic neuron context for iPSC-derived neurons (144) and in HEK293T for HEK293FT cells (2,539). The Cooper set without 17q21.31 (*MAPT*) is a post hoc analysis. **b** Within-locus AUROC of absolute predicted effect (skewed vs null variants) for the 26 Cooper loci with both classes, against the number of skewed–null pairs per locus (log scale). The *MAPT* locus contributes 95% of pairs to the pooled AUROC of 0.588; the *APOE* region (19q13) and the MHC (6p21) are the next largest. Dashed line, AUROC 0.5. MPRA, massively parallel reporter assay; AUROC, area under the receiver operating characteristic curve; iPSC, induced pluripotent stem cell; MHC, major histocompatibility complex

Secondary scores gave similar results (Table S5). Combining DNase and ATAC in HEK293T gave an AUROC of 0.636 (0.602 without *MAPT* and the MHC), and brain contexts gave 0.607 (0.664). A single-causal-variant Wakefield PIP from the ADRD GWAS was uninformative (AUROC 0.499 in 16 loci), whereas AlphaGenome 2 reached 0.614 in the same loci and added to the PIP in a logistic model with locus fixed effects (likelihood-ratio test *P* < 10^−15^); this too was driven by *MAPT*. Distance to the nearest TSS gave an AUROC of 0.532 (*P* = 0.047). In a PD MPRA in HEK293 cells (Farrow et al. 2024; 26 skewed variants, 25 of them in the 18 loci with both classes), the AUROC was 0.487 (*P* = 0.57).

Our recomputed labels were more liberal than the published ones, so we repeated the main analyses with the authors’ own selection (post hoc; Table S6): the variants they carried forward as significant from the first library into the second (182 with an rsID, 178 of them scored; 164 were also skewed in our labels, 7 null and 7 intermediate). With these labels the within-locus AUROC was 0.584 (*P* = 0.001, 12 loci) and 0.626 without *MAPT* and the MHC (*P* = 0.006, 10 loci, 57 skewed variants), and top-quartile sign agreement was 81% (50/62, *P* = 1 × 10^−6^). The authors’ selection favours the strongest first-library effects, and outside *MAPT* it rests on few loci, but it suggests that discrimination outside *MAPT* is weak rather than absent.

### The direction of strong predictions is reproducible, including in neurons (stages 4–5)

The clearest result concerned the sign of the effect (Fig. 3a). Among the 377 skewed Cooper variants, the predicted direction matched the MPRA in 63% (237/377, *P* = 7 × 10^−7^). In the top quartile of predicted effect, agreement rose to 76% (97/128, *P* = 4 × 10^−9^). Outside *MAPT*, overall agreement fell to 56% (85/151, *P* = 0.14), but top-quartile agreement stayed at 74% (31/42, *P* = 0.003). This last analysis was done after seeing the data, so we treated it as a hypothesis for stage 5. Neighbouring variants in one regulatory element are not independent; keeping one variant per 1-kb block (post hoc), top-quartile agreement was 79% (64/81, *P* = 7 × 10^−8^), and 78% outside *MAPT* (31/40, *P* = 3 × 10^−4^).

Stage 5 tested the hypothesis in an independent dataset. Hauser et al. (2026) assayed variants in regulatory elements across about 3 Mb around *MAPT* in iPSC-derived excitatory neurons and in HEK293FT cells; we used their published statistics. Before scoring, we fixed one primary test: in neurons, scored in the glutamatergic neuron context, top-quartile skewed variants agree in sign with the MPRA more often than chance. The test was met: 36 of 53 (68%, one-sided *P* = 0.006; Fig. 3a, Table 2). The 53 variants lay in 27 regulatory-element blocks; keeping one variant per block (post hoc), 20 of 27 agreed (*P* = 0.010), and a majority vote within blocks gave 18 correct, 8 incorrect and 1 tied (*P* = 0.038). Within blocks, the model also ranked skewed above null variants (AUROC 0.570 over 51 blocks, *P* = 0.006). Across all skewed variants, agreement was 56% (*P* = 0.11), and predicted and measured effects were uncorrelated (Spearman *ρ* ≈ 0).

In HEK293FT cells there was no signal: 49% top-quartile agreement and an AUROC of 0.486. That assay called 30% of variants significant. The two MPRA studies also agreed poorly with each other (post hoc). Of 21 Cooper-skewed variants also assayed by Hauser et al., 10 had the same sign in HEK293FT cells (7 of the 21 significant there) and 13 in neurons (2 significant). Across all 233 variants shared with the neuronal assay, the effects correlated weakly (Spearman *ρ* = 0.11).

## Discussion

Across five pre-specified stages, AlphaGenome 2 did one thing reproducibly. When it predicted a large allelic effect on chromatin accessibility, it usually predicted the right direction. This held in an AD/PSP MPRA in HEK293T cells (76%) and in an independent *MAPT* MPRA in iPSC-derived neurons (68%), and it held when only one variant per regulatory element was counted. The model did not reliably tell which variants in a locus are functional. Within-locus discrimination rested on a single locus in the first MPRA, was modest in the second and was absent in two HEK293 datasets. At the level of whole credible sets, predicted effects were not enriched relative to matched null variants in cortex. In the first MPRA, with the original authors’ stricter selection of skewed variants, discrimination outside *MAPT* was modest but significant (AUROC 0.63, post hoc), so it is weak rather than absent.

These results sit alongside, and do not contradict, earlier benchmarks. Sequence-to-expression models often got the direction of expression differences between individuals wrong (Huang et al. 2023; Sasse et al. 2023). Our directional result concerns a narrower question: chromatin accessibility of the highest-scoring variants, measured in reporter assays. The developers of AlphaGenome and AlphaGenome 2 evaluated them mainly on expression and accessibility QTL and enhancer–gene benchmarks pooled across traits (Avsec et al. 2026; Gayoso et al. 2026). A disease-focused, pre-specified test such as ours finds a smaller, more specific benefit.

The practical use is therefore narrow but concrete. For a credible set, the model can flag a few variants with strong predicted effects and say which allele should raise regulatory activity. That is a testable prediction for allele-specific assays or base editing. It should not be used to rank every variant in a locus, or to declare a locus mechanistically explained.

The substantia nigra analysis is a caution about conditioning. A predicted dopaminergic-neuron effect at *SNCA* 5′ looked strong (*z* = 5.4) but tracked the read depth of the conditioning cells, mainly through a wider null. Drawing all cell types from one study did not remove the oligodendrocyte signal, and the same thinning left a strong control intact, so the depth sensitivity belongs to this signal rather than to the thinning procedure. Reference cells for different cell types often come from different studies with different depths. Matching depth, or testing its effect, should be routine whenever conditioned predictions are compared across cell types. Two further points qualify this result. The model’s expression autoencoder was trained on a CZ CELLxGENE snapshot (16 March 2026) that probably included the substantia nigra cells we used for conditioning, so these cells were not unseen. And the predicted effect fell mostly on *SNCA-AS1*; antisense transcripts can regulate their sense gene, so this does not rule out an effect on *SNCA*, but it was not what the model predicted.

The *BIN1* positive control was recovered for expression but not for accessibility, where the largest predicted effect was in interneurons rather than microglia. Accessibility effects at a regulatory variant can appear in cell types where the element is open but does not drive the gene; for prioritising a cell type, the expression readout was the more specific of the two in this case.

The benchmarks also show a ceiling set by the assays themselves. The two *MAPT*-region MPRAs agreed on direction for only 10 of 21 shared skewed variants in HEK cells, and one called 30% of variants significant. The neuronal assay, with fewer and presumably more specific hits, was where the model’s directional signal replicated. Evaluations of variant-effect models should report assay concordance alongside model performance and prefer cell-matched assays where they exist.

The study has several limitations. All model outputs are predictions, and no variant was tested experimentally by us. The cell types assayed by MPRA (HEK293 and iPSC-derived neurons) differ from the disease-relevant cells, and episomal reporters lack native chromatin. *MAPT* dominates the first benchmark, and the 17q21.31 inversion region has unusual LD and haplotype structure. The Cooper labels were recomputed rather than taken from the publication, and our calls were somewhat more liberal (377 skewed variants vs 320 published across both libraries). Two implementation changes were made after seeing the data and are recorded in the analysis logs: a logistic model with locus fixed effects replaced a conditional logistic model, which did not run with loci of hundreds of variants, and bootstrap intervals were dropped. PSP and frontotemporal dementia GWAS data were not available to us, so PSP variants enter only through the Cooper MPRA. Finally, the PIP comparator assumes one causal variant per locus and uses no LD reference; a full fine-mapping comparator could perform better.

## Statements and declarations

### Ethics approval and consent to participate

Not applicable. The study used only publicly available, de-identified GWAS summary statistics, single-cell expression data and published MPRA results.

### Author contributions

F.X.G. conceived and designed the study, performed the analyses, interpreted the results and wrote the manuscript.

### Data availability

All inputs are public. The frozen analysis plans, variant tables, model outputs, results and the analysis notebook are deposited in Zenodo (https://doi.org/10.5281/zenodo.24752756). Folder names in the deposit follow the internal numbering of the analysis (stage5 to stage9 correspond to stages 1–5 here). Plan checksums (SHA-256, first 8 characters): stage 1, 2fc33aa0 (amendment 40a77b1b); stage 2, e72e67d1; stage 3, 9d0da974; stage 4, 410b8205; stage 5, 0c38e309. Stage 3b (follow-up stage), 89a6c305. AlphaGenome 2 was used under its non-commercial terms, and its outputs were not used to train other models. The deposited AlphaGenome 2 predictions are provided under and subject to the AlphaGenome Output Terms of Use (https://deepmind.google.com/science/alphagenome/output-terms); derived scores (absolute values, means across tracks) are marked as modifications. By using this information, you agree to AlphaGenome Output Terms of Use found at https://deepmind.google.com/science/alphagenome/output-terms.

### Code availability

Code and analysis plans that contain no model output are released under CC BY 4.0 in the same Zenodo record.

## Electronic supplementary material

**Table S1.** Stage 1: credible-set signals and primary endpoints in six cortical cell types.

| **Signal** | **Role** | **Variants** | **Accessibility, max over cell types: *z* (*q*)** | **Expression, max over cell types: *z* (*q*)** |
|---|---|---|---|---|
| ADRD *TMEM175* | Primary | 3 | −0.18 (0.59) | 0.44 (0.38) |
| ADRD *SETD1A/KAT8* | Primary | 7 | −0.57 (0.84) | 0.01 (0.47) |
| PD *SETD1A/KAT8* | Primary | 31 | 1.62 (0.38) | 1.98 (0.38) |
| DLB *SNCA* 5′ | Primary | 49 | −0.60 (0.84) | 0.45 (0.38) |
| PD *SNCA* 3′ | Primary | 3 | −0.98 (0.88) | −0.62 (0.84) |
| ADRD *BIN1* (rs6733839) | Positive control | 1 | 1.18 | 29.4 |
| DLB *BIN1* | Comparator | 2 | 1.68 | 22.96 |
| PD *SNCA* 5′ | Comparator | 7 | 0.12 | −0.12 |
| PD *SNCA* distal | Secondary | 18 | −0.83 | −2.59 |
| PD *TMEM175* (coding) | Coding | 1 | 0.51 | 0.06 |

*z* against 40 matched controls per variant (20,000 resamples); *q*, Benjamini–Hochberg within the ten primary tests; signals outside the primary family have no *q*. Per-cell-type values, for example *BIN1* rs6733839 expression in microglia (*z* = 44.8) and accessibility in MGE-derived interneurons (*z* = 8.7) and microglia (*z* = 4.6), are in the Zenodo deposit. ADRD, Alzheimer’s disease and related dementias; DLB, dementia with Lewy bodies; PD, Parkinson’s disease.

**Table S2.** DLB SNCA 5′ credible set: the ten variants with the highest PIP.

| **Variant (GRCh38, chr4)** | **PIP** | **GWAS *P*** |
|---|---|---|
| 89842209 C>A | 0.064 | 9.7 × 10<sup>-11</sup> |
| 89843548 C>T | 0.054 | 1.2 × 10<sup>-10</sup> |
| 89838405 C>T (rs3806789) | 0.054 | 1.2 × 10<sup>-10</sup> |
| 89839732 C>T | 0.051 | 1.2 × 10<sup>-10</sup> |
| 89843037 G>A | 0.049 | 1.3 × 10<sup>-10</sup> |
| 89837794 A>G | 0.046 | 1.5 × 10<sup>-10</sup> |
| 89842980 G>A | 0.045 | 1.5 × 10<sup>-10</sup> |
| 89842552 A>C | 0.044 | 1.5 × 10<sup>-10</sup> |
| 89870668 G>T | 0.042 | 1.5 × 10<sup>-10</sup> |
| 89869086 G>A | 0.036 | 1.7 × 10<sup>-10</sup> |

The set has 49 variants. rs3756059 (89836121 G>A) has PIP 0.017 in this set and 0.118 in the PD *SNCA* 5′ set. PIP, posterior inclusion probability.

**Table S3.** Effect of read depth on the substantia nigra statistic in dopaminergic neurons (stage 3)

| **Signal, condition** | **Observed *T* (× 10<sup>-3</sup>)** | **Null mean (× 10<sup>-3</sup>)** | **Null SD (× 10<sup>-3</sup>)** | ***z*** | ***P*** |
|---|---|---|---|---|---|
| DLB *SNCA* 5′, full depth | 17.3 | 10.1 | 1.33 | 5.39 | 5 × 10<sup>-5</sup> |
| DLB *SNCA* 5′, thinned to glial depth | 14.9 | 11.7 | 2.12 | 1.51 | 0.087 |
| DLB *SNCA* 5′, independent resample | 15.9 | 10.0 | 1.10 | 5.29 | 5 × 10<sup>-5</sup> |
| PD *SNCA* 3′, full depth | 8.9 | 8.0 | 2.81 | 0.32 | 0.31 |
| PD *SNCA* 3′, thinned to glial depth | 13.1 | 7.8 | 2.28 | 2.34 | 0.022 |
| PD *SNCA* 3′, independent resample | 10.1 | 7.7 | 1.92 | 1.23 | 0.11 |

*T*, PIP-weighted mean absolute predicted expression effect; null from 20,000 resamples of matched controls; *P* one-sided. The full-depth rows are stage 2. Robustness tests were pre-specified for DLB *SNCA* 5′; the PD *SNCA* 3′ rows are shown for comparison.

**Table S4.** Stage 3b: cell types from a single study (Kamath et al. 2022) and thinning of the BIN1 control.

| **Condition (source)** | **Median UMIs per cell** | **DLB *SNCA* 5′ *z*** | **PD *SNCA* 3′ *z*** | **PD *SETD1A/KAT8 z*** | ***BIN1* rs6733839 *z*** |
|---|---|---|---|---|---|
| Dopaminergic neurons (Kamath) | 27,592 | 5.35 | 0.32 | 2.50 | −0.38 |
| Other SNpc neurons (Kamath) | 6,938 | 3.65 | 1.43 | 0.08 | 0.52 |
| Oligodendrocytes (Kamath) | 6,557 | 4.11 | 5.30 | 1.57 | −0.38 |
| Astrocytes (Kamath) | 8,726 | −0.07 | 0.43 | 0.35 | −1.00 |
| Microglia (Kamath) | 4,749 | 0.94 | −0.05 | 0.82 | 80.87 |
| Oligodendrocytes (Siletti; stage 2) | 5,554 | 6.61 | 0.73 | 1.32 | −1.13 |
| Microglia (Siletti; stage 2) | 2,643 | 1.60 | 1.13 | 0.35 | 83.07 |
| Microglia (Siletti), thinned to 17.7% | 460 | — | — | — | 67.63 |

*z* of the PIP-weighted predicted expression effect against the stage-2 matched controls (20,000 resamples). Conditions shared with stage 2 use the same model predictions, but their z values differ slightly from Table 1 and Fig. 2a (for example 5.35 vs 5.39, 83.07 vs 84 and 1.32 vs 1.35) because the resampling draws are taken in a different order. Pre-specified criteria: DLB *SNCA* 5′ specific to dopaminergic neurons if *z* ≥ 3 there and above each Kamath glial type (met); *BIN1* recovered in Kamath microglia (met); thinning preserves a true signal if *BIN1 z* ≥ 3 after thinning (met). The PD *SNCA* 3′ oligodendrocyte value was not pre-specified. SNpc, substantia nigra pars compacta; UMI, unique molecular identifier.

**Table S5.** Stage 4 (Cooper MPRA): primary, secondary and comparator scores.

| **Score** | **Loci** | **Within-locus AUROC** | **Without *MAPT* and MHC** |
|---|---|---|---|
| AlphaGenome 2, DNase, HEK293T (primary) | 26 | 0.588 (*P* < 10<sup>-4</sup>) | 0.540 (*P* = 0.13) |
| AlphaGenome 2, DNase + ATAC, HEK293T | 26 | 0.636 | 0.602 |
| AlphaGenome 2, brain contexts (astrocyte, neural progenitor) | 26 | 0.607 | 0.664 |
| Wakefield PIP, ADRD GWAS | 16 | 0.499 | — |
| AlphaGenome 2, DNase, HEK293T, same 16 loci | 16 | 0.614 | — |
| Distance to nearest TSS (closer = higher) | 26 | 0.532 (*P* = 0.047) | — |

*P* from 10,000 within-locus permutations, where computed. PIP, posterior inclusion probability; TSS, transcription start site; MHC, major histocompatibility complex.

**Table S6.**
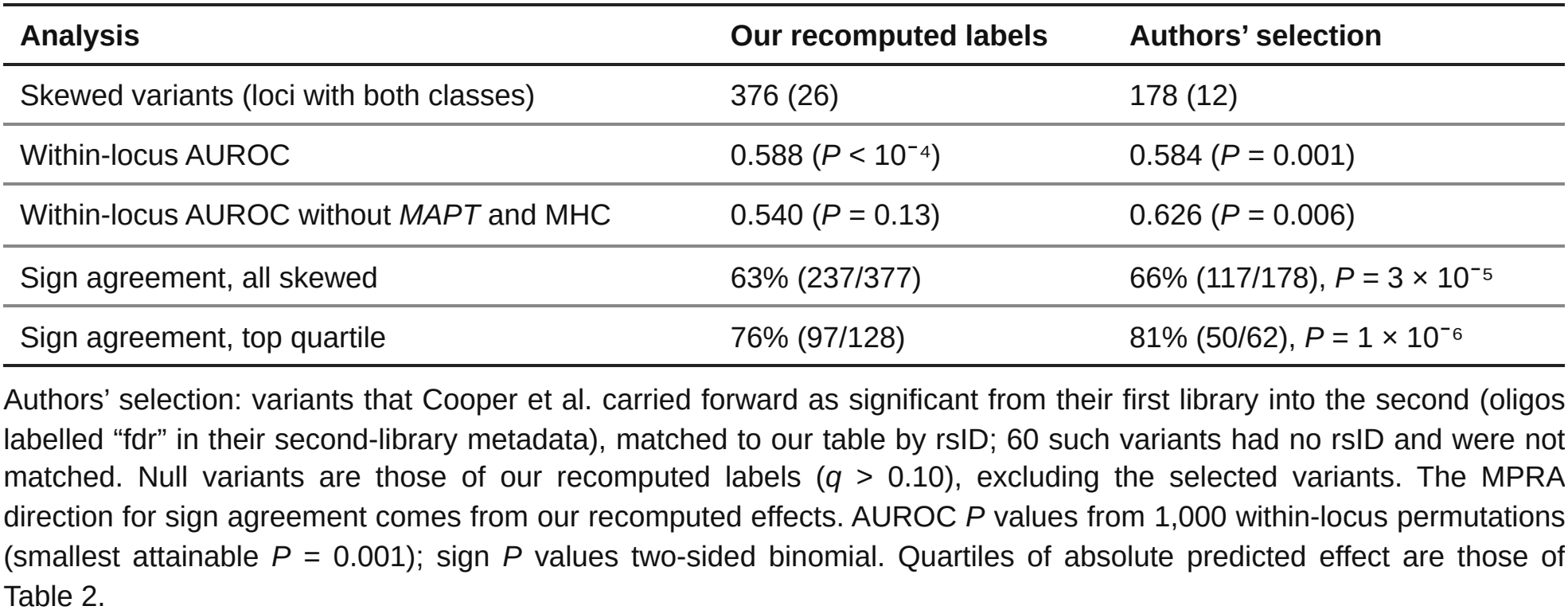
Stage 4 sensitivity analysis with the original authors’ selection of skewed variants (Cooper et al. 2022; post hoc)

## References

Avsec Ž, Latysheva N, Cheng J, Novati G, Taylor KR, Ward T, Bycroft C, Nicolaisen L, Arvaniti E, Pan J, Thomas R, Dutordoir V, Perino M, De S, Karollus A, Gayoso A, Sargeant T, Mottram A, Wong LH, Drotár P, Kosiorek A, Senior A, Tanburn R, Applebaum T, Basu S, Hassabis D, Kohli P (2026) Advancing regulatory variant effect prediction with AlphaGenome. Nature 649:1206–1218. 10.1038/s41586-025-10014-0

Bellenguez C, Küçükali F, Jansen IE, et al (2022) New insights into the genetic etiology of Alzheimer’s disease and related dementias. Nat Genet 54:412–436. 10.1038/s41588-022-01024-z

Bryois J, Calini D, Macnair W, Foo L, Urich E, Ortmann W, Iglesias VA, Selvaraj S, Nutma E, Marzin M, Amor S, Williams A, Castelo-Branco G, Menon V, De Jager P, Malhotra D (2022) Cell-type-specific cis-eQTLs in eight human brain cell types identify novel risk genes for psychiatric and neurological disorders. Nat Neurosci 25:1104–1112. 10.1038/s41593-022-01128-z

Chia R, Sabir MS, Bandres-Ciga S, et al (2021) Genome sequencing analysis identifies new loci associated with Lewy body dementia and provides insights into its genetic architecture. Nat Genet 53:294–303. 10.1038/s41588-021-00785-3

Cooper YA, Teyssier N, Dräger NM, Guo Q, Davis JE, Sattler SM, Yang Z, Patel A, Wu S, Kosuri S, Coppola G, Kampmann M, Geschwind DH (2022) Functional regulatory variants implicate distinct transcriptional networks in dementia. Science 377:eabi8654. 10.1126/science.abi8654

CZI Cell Science Program, Abdulla S, Aevermann B, et al (2025) CZ CELLxGENE Discover: a single-cell data platform for scalable exploration, analysis and modeling of aggregated data. Nucleic Acids Res 53:D886–D900. 10.1093/nar/gkae1142

Farrow SL, Gokuladhas S, Schierding W, Pudjihartono M, Perry JK, Cooper AA, O’Sullivan JM (2024) Identification of 27 allele-specific regulatory variants in Parkinson’s disease using a massively parallel reporter assay. NPJ Parkinsons Dis 10:44. 10.1038/s41531-024-00659-5

Gayoso A, Mottram A, Karollus A, Novati G, Drotar P, Reid J, Meng-Papaxanthos L, Kosiorek A, Arvaniti E, Dutordoir V, De S, Ward T, Hong Wong L, Perino M, Taylor K, Cheng J, Latysheva N, Pan J, Hariharan D, Bycroft C, Nicolaisen L, Hassabis D, Kohli P, Avsec Z (2026) AlphaGenome 2 predicts regulatory activity and variant effects across cell states. bioRxiv. 10.64898/2026.11.11.765857

Giambartolomei C, Vukcevic D, Schadt EE, Franke L, Hingorani AD, Wallace C, Plagnol V (2014) Bayesian test for colocalisation between pairs of genetic association studies using summary statistics. PLoS Genet 10:e1004383. 10.1371/journal.pgen.1004383

Hauser RM, Limbo HL, Brazell JN, Moyers BA, Lauzon SN, Barinaga EA, Johnston SQ, Rogers BB, Taylor JW, Cochran JN (2026) Promoter mutagenesis and a massively parallel reporter screen of the MAPT locus identifies cis-regulatory elements and genetic variation effects. bioRxiv. 10.64898/2026.03.06.710116

Huang C, Shuai RW, Baokar P, Chung R, Rastogi R, Kathail P, Ioannidis NM (2023) Personal transcriptome variation is poorly explained by current genomic deep learning models. Nat Genet 55:2056–2059. 10.1038/s41588-023-01574-w

Kamath T, Abdulraouf A, Burris SJ, Langlieb J, Gazestani V, Nadaf NM, Balderrama K, Vanderburg C, Macosko EZ (2022) Single-cell genomic profiling of human dopamine neurons identifies a population that selectively degenerates in Parkinson’s disease. Nat Neurosci 25:588–595. 10.1038/s41593-022-01061-1

Nalls MA, Blauwendraat C, Vallerga CL, et al (2019) Identification of novel risk loci, causal insights, and heritable risk for Parkinson’s disease: a meta-analysis of genome-wide association studies. Lancet Neurol 18:1091–1102. 10.1016/S1474-4422(19)30320-5

Sasse A, Ng B, Spiro AE, Tasaki S, Bennett DA, Gaiteri C, De Jager PL, Chikina M, Mostafavi S (2023) Benchmarking of deep neural networks for predicting personal gene expression from DNA sequence highlights shortcomings. Nat Genet 55:2060–2064. 10.1038/s41588-023-01524-6

Sigalova O, De Man J, Theunis K, Aerts S, Demeulemeester J, Pančíková A (2026) Summary statistics ‘Modeling cis-regulatory variation in brain enhancers across a large Parkinson’s disease cohort’ (preprint) [Dataset]. Zenodo. 10.5281/zenodo.19630321

Siletti K, Hodge R, Mossi Albiach A, Lee KW, Ding SL, Hu L, Lönnerberg P, Bakken T, Casper T, Clark M, Dee N, Gloe J, Hirschstein D, Shapovalova NV, Keene CD, Nyhus J, Tung H, Yanny AM, Arenas E, Lein ES, Linnarsson S (2023) Transcriptomic diversity of cell types across the adult human brain. Science 382:eadd7046. 10.1126/science.add7046

van Rheenen W, van der Spek RAA, Bakker MK, et al (2021) Common and rare variant association analyses in amyotrophic lateral sclerosis identify 15 risk loci with distinct genetic architectures and neuron-specific biology. Nat Genet 53:1636–1648. 10.1038/s41588-021-00973-1

Wakefield J (2009) Bayes factors for genome-wide association studies: comparison with P-values. Genet Epidemiol 33:79–86. 10.1002/gepi.20359

Wang G, Sarkar A, Carbonetto P, Stephens M (2020) A simple new approach to variable selection in regression, with application to genetic fine mapping. J R Stat Soc Series B Stat Methodol 82:1273–1300. 10.1111/rssb.12388

